# ATM regulates actin and centriolar satellites to control primary ciliogenesis

**DOI:** 10.64898/2026.12.16.774464

**Authors:** Ruth M. Kearney, Sarah O’Neill, Giulia Bastianello, Virginie Hamel, Paul Guichard, Marco Foiani, Ciaran G. Morrison

**Affiliations:** Centre for Chromosome Biology, School of Biological and Chemical Sciences, University of Galway, Galway, Ireland; IFOM, the FIRC Institute of Molecular Oncology, Milan, Italy; Istituto di Genetica Molecolare, CNR, Pavia, Italy; University of Geneva, Department of Molecular and Cellular Biology, Geneva, Switzerland

**Keywords:** primary cilium, centriole, centrosome, actin, mitosis, cell cycle

## Abstract

Ataxia-telangiectasia mutated (ATM) is a large serine-threonine kinase that directs nuclear and cytoskeleton responses to DNA damage and mechanical stresses. Mutations in *ATM* cause ataxia-telangiectasia, a complex neurodegenerative disorder. We explored potential links between ATM and the actin cytoskeleton and found that ATM-deficient cells show increased peri-centrosomal F-actin, accompanied by increased centriolar satellite accumulation. ATM-deficient or inhibited cells exhibited significantly reduced cilium frequency and length following serum starvation. *ATM* KO cells displayed impaired ciliary Smoothened accumulation following Hedgehog pathway activation, showing that ATM deficiency also impairs cilium function. Kinase-dead ATM failed to rescue the defect, demonstrating that ciliogenesis requires ATM kinase activity. Notably, pharmacological inhibition of actin polymerization restored ciliation frequency and functioning to wild-type levels, and reduced the aberrant centriolar satellite accumulation, supporting a model in which ATM controls ciliogenesis by modulating actin stabilization and centriolar satellites. These findings identify ATM as a novel ciliogenesis regulator and raise the possibility that ciliary dysfunction contributes to ataxia-telangiectasia pathology.

## Introduction

Ataxia-telangiectasia (A-T) is a neurodegenerative disorder caused by mutations in *ATM,* a gene that encodes a large serine-threonine kinase, ataxia-telangiectasia mutated. A key question is how ATM deficiency leads to the degenerative loss of cerebellar neurons ^1^. ATM is a key component of the mammalian DNA damage response and its absence leads to profound deficits in responding to genotoxic stresses (reviewed by ^1–3^). The complex, predominantly nuclear, mechanisms by which ATM regulates the cell cycle and DNA repair have been explored over many years, but ATM has additional functions outside the nucleus, at mitochondria and the endoplasmic reticulum, and at peroxisomes and pre-synaptic vesicles, as well as in the cytoskeleton ^4–9^. Previous studies have indicated cytoplasmic roles for ATM in neurons ^4,5^, so the further exploration of extra-nuclear ATM functions is of potential importance in understanding A-T.

We sought to examine the effects of ATM deficiency on cytoplasmic actin. An interaction between ATM and the actin cytoskeleton has been described as a mechanism that allows ATM to phosphorylate its substrates during cell stretching or after cytoskeletal stress ^9^. Candidate targets that link ATM and the actin network include cortactin, which has been shown to be phosphorylated by ATM in response to hypoxia ^10^, or the Arp2/3 complex, which regulates actin filament branching and which has been found to interact with ATM ^9^.

Alterations in actin dynamics could potentially affect centrosomes, which can act as actin organizing centres ^11,12^, or primary cilia, antenna-like microtubule structures that extend from the surface of most human cell types to sense biochemical and mechanical signals ^13,14^. Actin polymerization tends to inhibit primary ciliogenesis (^15^; reviewed by ^16,17^), with actin filaments potentially acting as a diffusional barrier around centrioles ^18^. Such a barrier would impact centriolar satellites (CS), heterogeneous, granular cytosolic assemblies of proteins scaffolded by PCM1 that carry different client proteins to and from centrioles in a microtubule-dependent manner ^19^. CS regulate multiple cellular processes, including ciliogenesis ^20–24^. Defects in cilium formation or function cause a complex range of developmental abnormalities that affect the kidney, eye, liver, brain and skeleton, termed ciliopathies^25,26^.

Here, we use reverse genetic approaches to test whether ATM deficiency affects the actin network and CS. We find an abnormal stabilization of actin in cells that lack ATM and that CS dynamics are altered in ATM-deficient cells. We then find that ATM and its catalytic activity are required for primary cilium formation and correct functioning. Strikingly, inhibition of actin polymerization restores cilium frequency and functioning in ATM-deficient cells. These observations provide evidence for a novel function of ATM in the regulation of the primary cilium.

## Results and discussion

### Altered actin and CS dynamics in ATM-deficient cells

To explore cytoplasmic roles for ATM, we examined ATM-deficient hTERT-RPE1 (RPE1) cells that were generated using genome editing. RPE1 cells are of particular relevance to our study because they form primary cilia with high frequency upon serum starvation. One line, *ATM^−/−^* KO1 ^27^, contains a single base insertion in exon 63, the last protein-coding exon of the gene. *ATM^−/−^* KO2 is a compound heterozygote containing deletions between coding exons 3 and 6. Both lines showed the loss of ATM protein by immunoblot, as well as significantly reduced DNA damage-induced phospho-ATM and γ-H2AX focus formation, confirming the deficiency of ATM, albeit with some residual signal still detectable (Fig. S1A-G).

We found that ATM-deficient cells showed an increase in peri-centrosomal cytosolic actin signal before (1.8-fold) and after serum starvation (1.5-fold) (Fig. 1A, B), indicating altered local actin organization. Similar increases were seen when we measured the total actin signal within cells, but these were not statistically significant (Fig. S2A, B). We also observed that CS distribution, as determined by the intensity of the satellite components PCM1 and CEP290, was strongly affected by the absence of ATM, with increased CS signal persisting after serum starvation in ATM-deficient cells compared to wild-type controls (Fig. 1E-H). Dynamic CS remodelling is an established process during ciliogenesis that allows both positive and negative ciliary regulators to associate with nascent cilia ^28^. As both peri-centrosomal actin organization and CS remodelling are closely linked to ciliogenesis, these observations prompted us to ask whether the loss of ATM affects primary cilium assembly and function.

**Figure 1.**
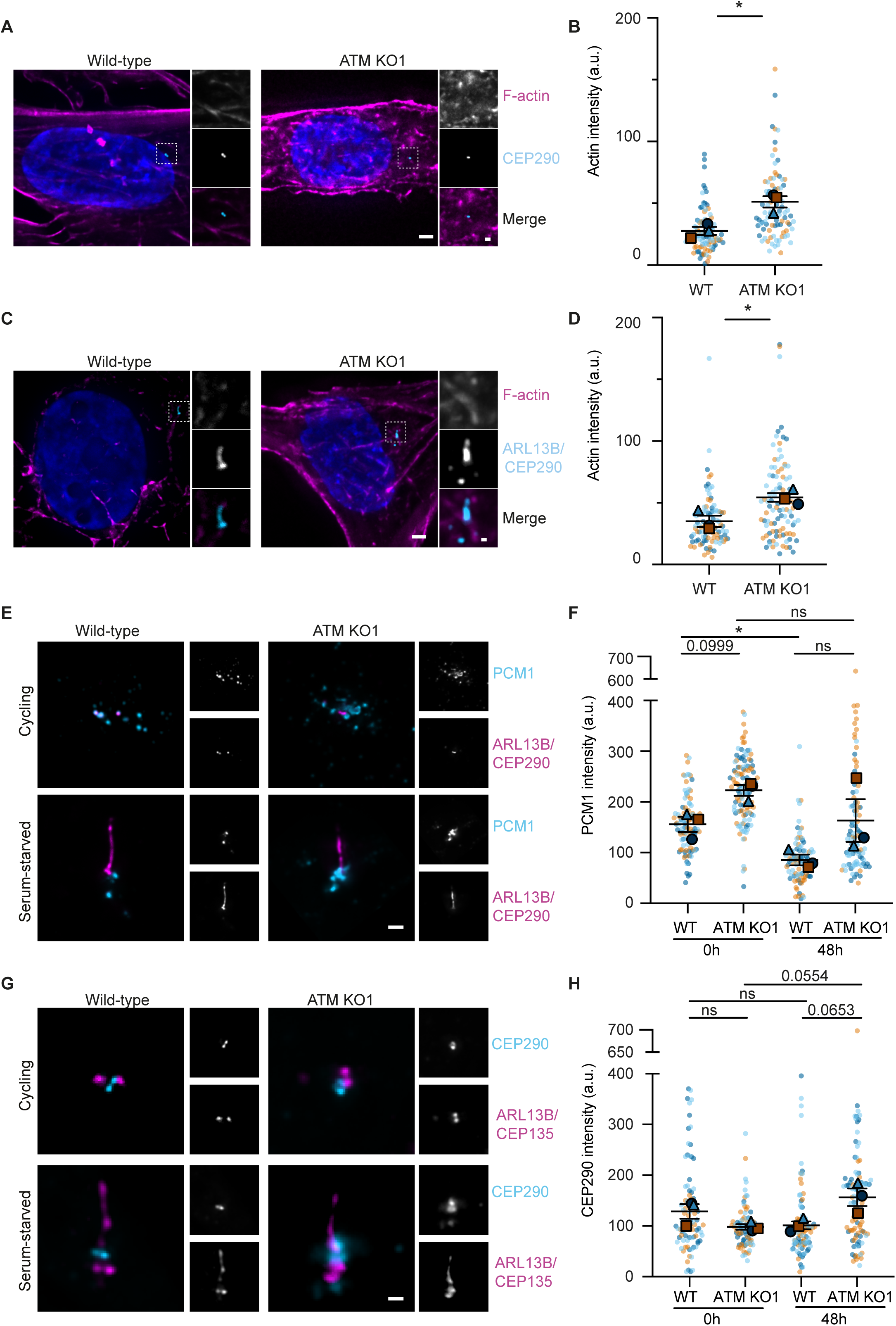
Altered actin and centriolar satellites in ATM-deficient cells. **A.** Fluorescence microscopy of F-actin, visualized with phalloidin, together with ARL13B and CEP290 in cycling wild-type and ATM KO1 RPE1 cells. Scale bars: main images, 2µm; insets, 0.2µm. **B.** Quantitation of centrosome-proximal F-actin expressed as average intensity of phalloidin fluorescence (arbitrary units, a.u.) within a 2µm diameter circle centred on the centrosome marked by CEP290. Results are from three biological replicates, with orange, navy, and blue-coloured shapes representing different replicates. At least 20 centrosomes were measured per condition. **C.** Fluorescence microscopy of F-actin, visualized with phalloidin, together with ARL13B and CEP290 in wild-type and ATM KO1 RPE1 cells after 48h serum starvation in 0.1% FBS. Scale bars: main images, 2µm; insets, 0.2µm. **D.** Quantitation of centrosome-proximal F-actin expressed as average intensity of phalloidin fluorescence (a.u.) within a 2µm diameter circle centred on the centrosome marked by CEP290. Co-staining with ARL13B was used to restrict measurements to ciliated cells. Results are from three biological replicates, with orange, navy, and blue-coloured shapes representing different replicates. At least 30 centrosomes were measured per condition. **E.** Microscopy of PCM1, with CEP290 used to locate the centrosome, in cycling wild-type and ATM KO1 cells and after 48h serum starvation. ARL13B was co-stained so that measurements could be restricted to ciliated cells. Scale bar: 1µm. **F.** Quantitation of satellite accumulation around the centrosome, expressed as the average intensity of PCM1 fluorescence (a.u.) within a 6µm diameter circle centred on the CEP290 signal in cycling wild-type and ATM KO1 cells and after 48 hours of serum starvation in 0.1% FBS. Results are from three biological replicates, with orange, navy, and blue-coloured shapes representing different replicates. At least 30 centrosomes were measured per condition. **G.** Microscopy of CEP290, with CEP135 used to locate the centrosome, in cycling wild-type and ATM KO1 cells and after 48h serum starvation. ARL13B was co-stained so that measurements could be restricted to ciliated cells. Scale bar: 1µm. **H.** Quantitation of CEP290 around the centrosome, expressed as the average intensity of fluorescence (a.u.) within a 6 µm diameter circle centred on the CEP290 signal in wild-type and ATM KO1 cells. Results are from three biological replicates, with orange, navy, and blue-coloured shapes representing different replicates. At least 20 centrosomes were measured per condition. Graphs show means + SEM and P values were calculated by paired two-tailed test. *, P < 0.05; P > 0.1 was considered ns, not significant.

### ATM and its catalytic activity are required for ciliogenesis

After 48h of serum starvation, both clones showed greatly impaired levels of primary ciliogenesis, with 42 ± 5.1% ciliation in *ATM^−/−^* KO1 cells against 76 ± 8.4% in control RPE1 cells (Fig. 2A, B) and 37 ± 12.3% *of ATM^−/−^* KO2 cells having cilia, compared with 71 ± 9.5% of controls (Fig. 2C). Notably, in the few ATM-deficient cells that did form cilia, treatment with Smoothened agonist led to only 6.7 ± 3.3% of cells directing Smoothened to the primary cilium compared to 84.9 ± 4.2% of wild-type controls (Fig. 2D, E), showing that ATM is required for normal cilium function. Furthermore, cilium length was reduced in ATM-deficient cells, with a mean length of 3.4 ± 0.3µm seen in *ATM^−/−^* KO1 cells after 48h of serum starvation, while wild-type cells showed 4.4 ± 0.5µm (Fig. 2F). Thus, ATM deficiency affects not only the frequency and morphology of primary cilia, but also their signalling competence.

**Figure 2.**
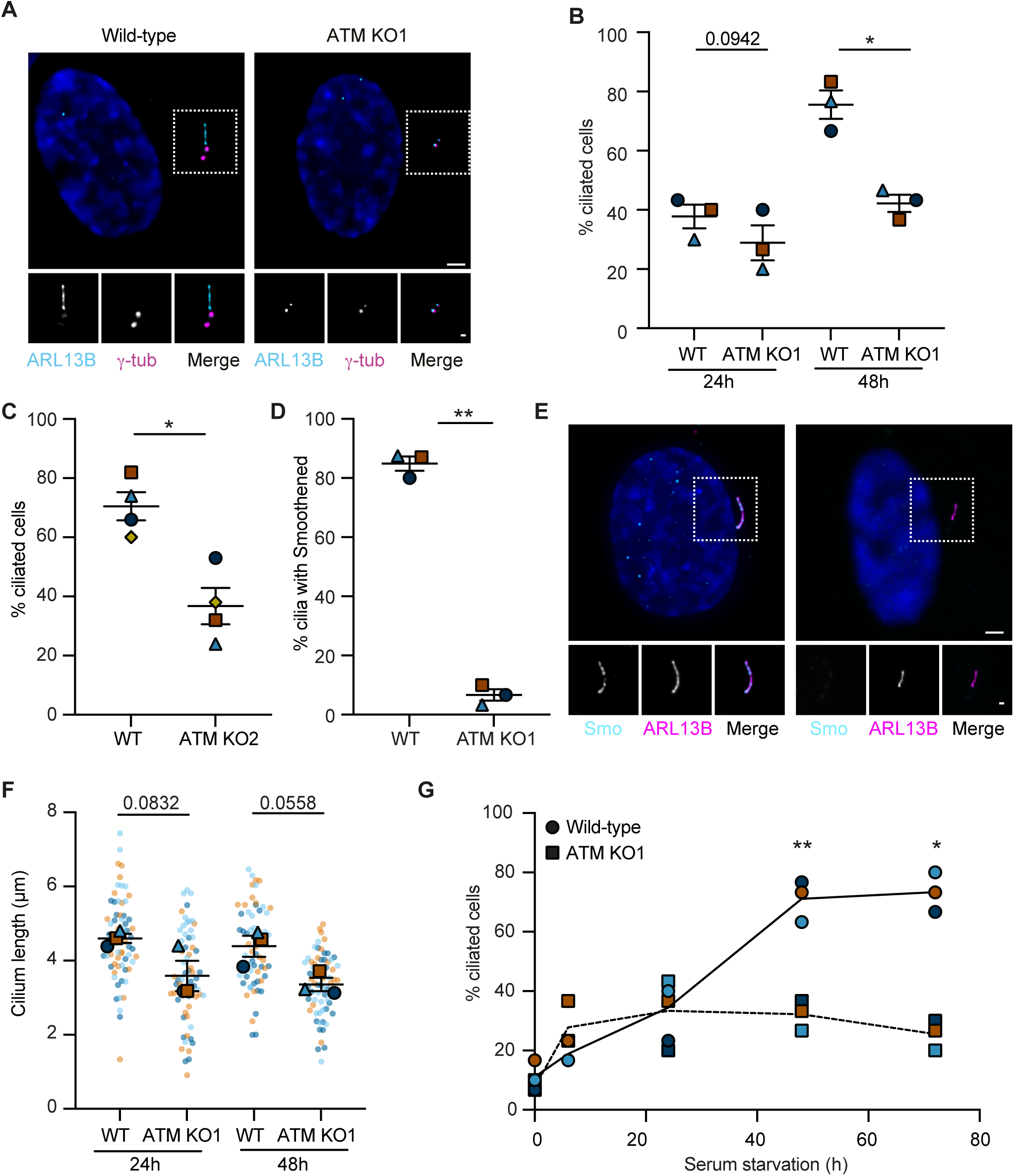
Defective ciliogenesis in ATM-deficient cells A. Immunofluorescence microscopy of ARL13B and γ-tubulin in wild-type (WT) and CRISPR edited ATM KO1 hTERT-RPE1 cells after 48h serum starvation in medium containing 0.1% FBS. Images are representative of 3 independent experiments. Scale bars: main images, 2µm; insets, 0.5µm. **B., C.** Quantitation of the percentages of cells with a cilium, scored as an ARL13B-positive axoneme emanating from a γ-tubulin-labelled centrosome, in B. ATM KO1 cells after 24h and 48h serum starvation and in C. ATM KO2 cells after 48h serum starvation. Results are from three biological replicates, with orange, navy, and blue-coloured shapes representing different replicates. At least 30 cells were measured per condition. **D.** Quantitation of the length of ARL13B-positive axonemes in ciliated WT and ATM KO1 cells after 24h and 48h serum starvation. Results are from three biological replicates, with orange, navy, and blue-coloured shapes representing different replicates. At least 30 centrosomes were measured per condition. **E.** Fluorescence microscopy of Smoothened recruitment to cilia. WT and ATM KO1 cells were serum starved for 43h, treated with 500nM SAG for a further 5h, then fixed and stained for Smoothened and ARL13B. Scale bars: main images, 2µm; insets, 0.5µm. **F.** Quantitation of Smoothened recruitment to cilia. Data show the percentage of ARL13B positive cilia containing detectable Smoothened. Results are from three biological replicates, with orange, navy, and blue-coloured shapes representing different replicates. At least 30 cells were measured per condition. **G.** Timecourse of ciliogenesis in WT and ATM KO1 cells, scored as in B. at 0, 6, 24, 48 and 72h after transfer to 0.1% FBS. Results are from three biological replicates, with orange, navy, and blue-coloured shapes representing different replicates. At least 30 centrosomes were measured per condition. Graphs show means + SEM and P values were calculated by paired two-tailed test. *, P < 0.05; **, P < 0.01; P > 0.1 was considered ns, not significant.

To determine whether ATM is required for cilium formation or maintenance, we next followed ciliogenesis over time during serum starvation. Initial levels of ciliogenesis in ATM-deficient cells were similar to those in wild-type cells, but that this declined after 24h of serum starvation (Fig. 2G). This observation suggests that ATM is primarily required for cilium maintenance rather than initiation.

We then examined whether these ciliation defects were observed in other models of ATM deficiency. siRNA-mediated knockdown of *ATM* (Fig. S2C) reduced the primary cilium frequency to 33 ± 6.6% from 53 ± 9.0% in cells treated with control siRNA (Fig. 3A). Fibroblasts from an A-T patient showed only 2 ± 2.8% ciliation after 24h serum starvation against 37 ± 3.8% in control fibroblasts from an age- and sex-matched individual, with the corresponding figures after 48h serum starvation being 10 ± 11.8% ciliation in the A-T fibroblasts compared with 68 ± 3.8% in (Fig. 3B). To extend our findings to a disease-relevant neuronal model, we differentiated cortical neurons from hiPSCs derived from an apparently normal individual and from an A-T patient. We observed a mean ratio of 0.74 ± 0.04 (s.e.m.) of centrosomes with cilia in cortical neurons differentiated from iPSCs generated from the apparently normal individual, while neurons derived from the A-T patient had a greatly reduced ratio of 0.27 ± 0.05 cilia per centrosome (Fig. 3C). These data demonstrate that the loss of ATM impairs primary cilium formation and functioning.

**Figure 3.**
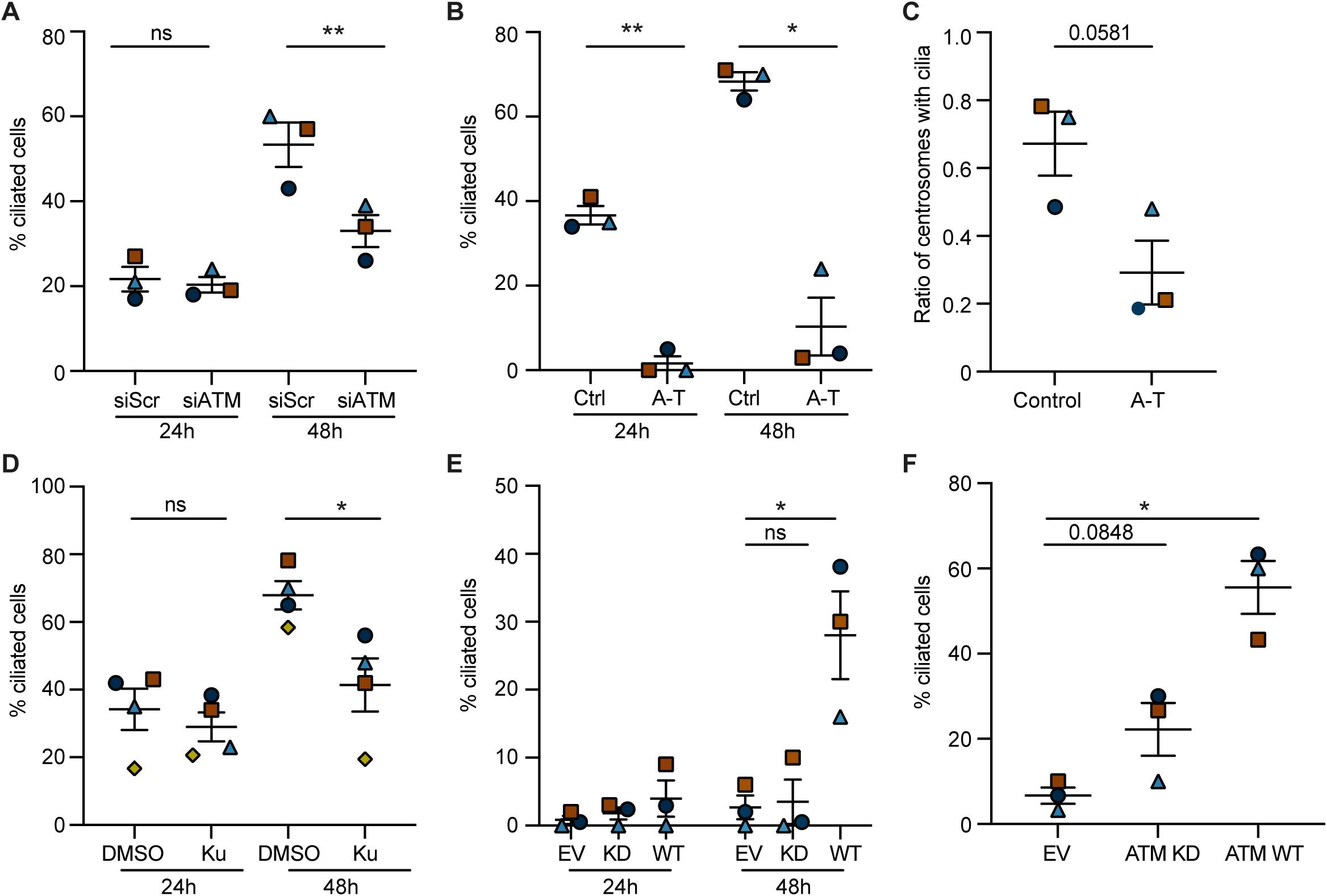
Requirement for ATM kinase activity in ciliogenesis. **A.** Quantitation of the proportion of ciliated cells after depletion of ATM by RNA interference. WT RPE1 cells were transfected with non-targeting control siRNA or ATM-targeting siRNA using Lipofectamine 2000, left for 24h, then serum starved in 0.1% FBS for 24h or 48h before fixation. Results are from three biological replicates, with orange, navy, and blue-coloured shapes representing different replicates. At least 30 cells were scored at each timepoint by staining for ARL13B and γ-tubulin. **B.** Quantitation of the proportion of ciliated cells in SV-40 immortalized fibroblasts from an individual with A-T (GM05823, Coriell) and from an apparently normal, age- and sex-matched donor fibroblast line (AG06234C, Coriell) serum starved for 24h or 48h in 0.1% FBS. Results are from three biological replicates, with orange, navy, and blue-coloured shapes representing different replicates. At least 30 cells were scored at each timepoint by staining for ARL13B and γ-tubulin. **C.** Quantitation of ciliation in cortical neurons differentiated for 14 days from iPSCs derived from an individual with A-T and from an apparently normal individual. Cortical neurons were generated by lentiviral expression of NGN2 in hiPSCs (control line HPSI1013i-kuxp_1; A-T clone 530#18) and analyzed at day 14 of differentiation. Cilia were scored by staining for ARL13B and Cep135. **D.** Quantitation of the proportion of ciliated cells in hTERT-RPE1 cells treated with 15 µM of the ATM kinase inhibitor KU60019, or with DMSO vehicle, for 24h before serum starvation and continuously thereafter for a further 24h or 48h. Results are from three biological replicates, with orange, navy, and blue-coloured shapes representing different replicates. At least 30 cells were scored at each timepoint by staining for ARL13B and γ-tubulin. **E., F.** Quantitation of ciliation after transient expression of wild-type or kinase-dead ATM in **E.** A T fibroblasts serum starved for 24h or 48h and **F.** ATM KO1 RPE1 cells serum starved for 48h. Cells were co-transfected with pcDNA3.1-Flag-His-ATM WT or Flag-His-ATM KD, together with pMaxGFP as a transfection marker, left for 24h, then serum starved. Only GFP-positive cells were scored. Results are from three biological replicates, with orange, navy, and blue-coloured shapes representing different replicates. At least 30 cells were scored at each timepoint by staining for ARL13B and γ-tubulin. Graphs show means + SEM and P values were calculated by paired two-tailed t-test. *, P < 0.05; **, P < 0.01; P > 0.1 was considered ns, not significant.

Next, to test whether ATM kinase activity is needed for ciliogenesis, we treated RPE1 cells with the ATM inhibitor, KU60019. We found that KU60019 treatment reduced primary ciliogenesis to 41 ± 15.7% from 68 ± 8.3% in vehicle-treated controls (Fig. 3D; Fig. S2D), showing that inhibition of the kinase impairs ciliogenesis. This observation was supported by rescue experiments in ATM-deficient fibroblasts and RPE1 cells in which ciliation was restored to a significant extent by transgenic expression of wild-type, but not kinase-dead, ATM (Fig. 3E, F; Fig. S2E, F; ^29^). These findings show that ATM kinase activity is required for cilium formation.

### ATM localizes between centrioles but this localization is dispensable for ciliogenesis

We next explored whether ATM’s location might indicate a potential mechanism for the involvement of ATM kinase in primary ciliogenesis. Previous studies have implicated ATM in several activities of the centrosome, the main microtubule organizing centre of animal somatic cells. We and others found that ATM is required for DNA damage-induced centrosome overduplication ^30–32^. ATM is involved in mitotic spindle assembly through its phosphorylation of CEP63 ^33,34^ and it plays a role in regulating the clustering of multiple centrosomes in cancer cells by KIFC1 ^35^. Consistent with these functions, localization of ATM to mitotic centrosomes had been described in previous microscopy studies ^36,37^, suggesting that a centrosome-associated ATM activity might be involved in directing ciliogenesis. As these older studies had not defined a specific position for ATM within the centrosome, we used U-ExM and SIM to determine this localization. ATM formed filamentous structures between the centriolar proximal ends in RPE1, HEK293, U2OS and lymphoblastoid cells (Fig. 4A, B; Fig. S3A, B, C). This localization was not seen in ATM-deficient lymphoblastoid cells from an A-T patient, and was lost in ATM-deficient RPE1 cells, confirming the specificity of the antibodies used in the imaging experiments (Fig. 4C, S3C). Strikingly, we found that ATM was lost from this proximal end distribution in cells where the centriolar linker was ablated by disruption of the *CEP250* gene that encodes C-NAP1 and restored by transgenic expression of C-NAP1 (^38^; Fig. 4B, D). This observation suggested that ATM might be interacting or co-localizing with the centriolar linker complex. However, we observed no impact of ATM deficiency on inter-centriolar distances (Fig. S3D, E) and no co-localization of ATM with the major linker component, rootletin (Fig. 4E). Together, these data demonstrate that the filamentous distribution of centrosomal ATM is distinct from the centriolar linker, although dependent on C-NAP1 for its positioning.

**Figure 4.**
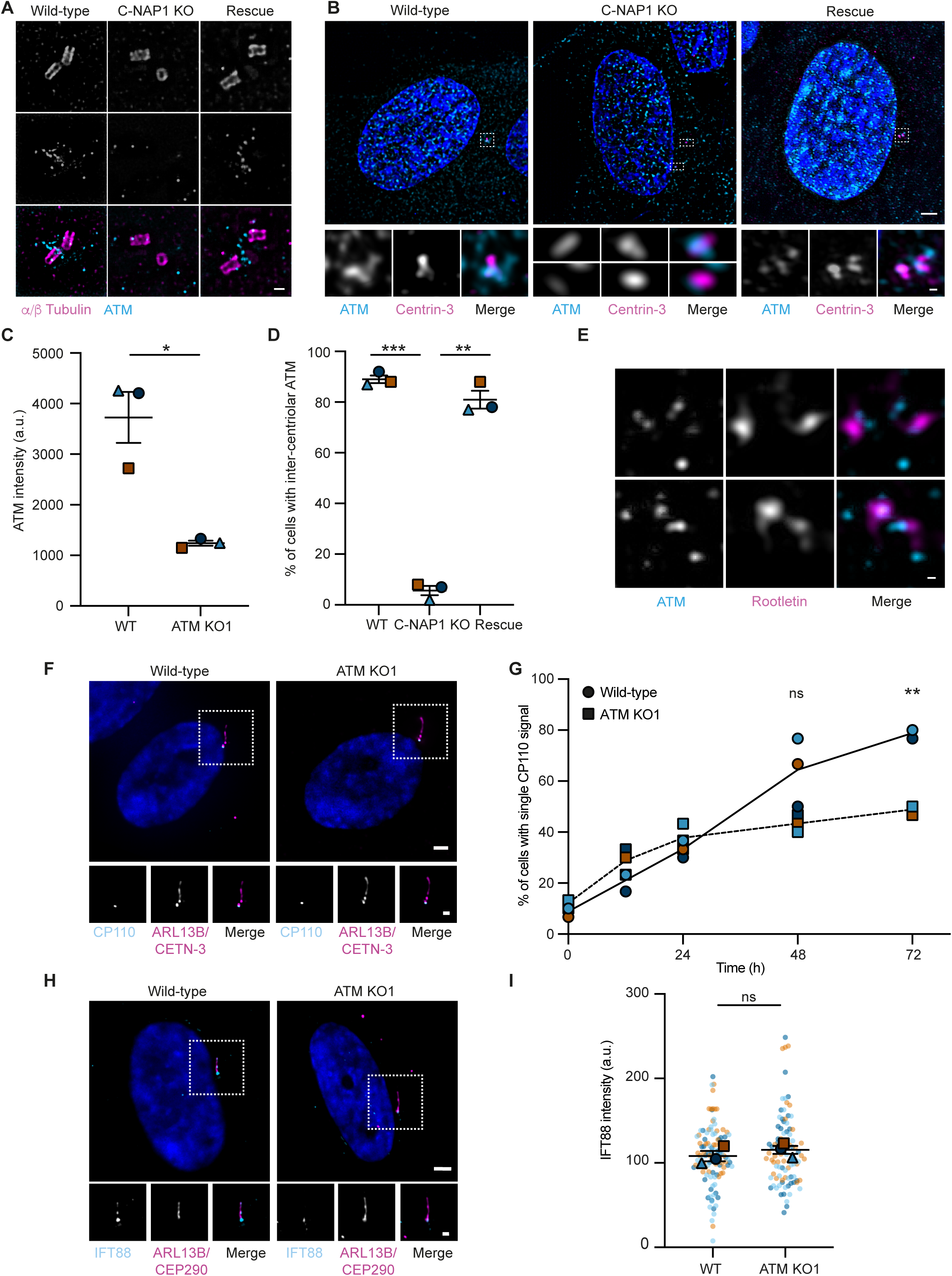
C-NAP1-dependent centrosome localization of ATM A. U-ExM visualization of ATM and α/β-tubulin in wild-type, C-NAP1 knockout and C-NAP1 rescue RPE1 cells. Images are representative of 3 independent experiments. Scale bar: 1µm. **B.** SIM visualization of ATM and centrin-3 in cycling wild-type, C-NAP1 knockout and C-NAP1 rescue RPE1 cells. Scale bars: main images, 2µm; insets, 0.2µm. **C.** Quantitation of centrosomal ATM fluorescence intensity in wild-type and ATM KO1 cells, measured as sum of intensity within an 8µm diameter circle centred on the centrosome marked by α/β-tubulin staining in U-ExM experiments. Results are from three biological replicates, with orange, navy, and blue-coloured shapes representing different replicates. At least 20 cells were scored for each condition per replicate. **D.** Quantitation of the proportion of cells carrying a detectable ATM signal at the centrosome in WT, C-NAP1 knockout and C-NAP1 rescue cells, scored from U-ExM images as a discrete ATM structure between centrioles marked by α/β-tubulin. Each cell was scored present or absent. Results are from three biological replicates, with orange, navy, and blue-coloured shapes representing different replicates. At least 20 cells were scored for each condition per replicate. **E.** SIM visualization of ATM and rootletin in cycling wild-type RPE1 cells. Scale bar: 0.2µm. **F.** Immunofluorescence microscopy of CP110 at the centrioles of wild-type and ATM KO1 RPE1 cells 48h after transfer to medium containing 0.1% FBS. Centrioles were counterstained for Centrin-3 so that CP110 foci could be assigned to individual centrioles. Images are representative of 3 independent experiments. Scale bars: main images, 2µm; insets, 0.5µm. **G.** Quantitation of the timecourse of CP110 removal in wild-type and ATM KO1 cells, scored as the proportion of cells retaining CP110 at the mother centriole only, identified by Centrin-3, at the indicated time after transfer to medium containing 0.1% FBS. At least 30 cells were scored per experiment at each timepoint. Results are from three biological replicates, with orange, navy, and blue-coloured shapes representing different replicates. At least 30 cells were scored for each condition per replicate. Lines join the means of 3 independent experiments. **H.** Microscopy of IFT88 and ARL13B, in wild-type and ATM KO1 cells after 48h serum starvation. Images are representative of 3 independent experiments. Scale bars: main images, 2µm; insets, 0.5µm. **I.** Quantitation of ciliary IFT88, expressed as mean IFT88 intensity along the ARL13B-positive axoneme. Results are from three biological replicates, with orange, navy, and blue-coloured shapes representing different replicates. At least 30 cells were scored for each condition per replicate. Graphs show means + SEM of 3 independent experiments. P values were calculated by paired two-tailed t-test. *, P < 0.05; **, P < 0.01; ***, P < 0.001; P > 0.1 was considered ns, not significant.

The localization of ATM to the proximal region of the centriole is consistent with its established function in an ATM-dependent, Plk1-mediated inhibition of the Never in mitosis A (NIMA)-related kinase 2A (NEK2A) after ionizing radiation (IR) to block the separation of duplicated centrosomes that accompanies normal entry into M phase ^39,40^. This acts through inhibition of NEK2A, which normally phosphorylates C-NAP1 to release centrosome cohesion ^41^. This inhibitory function blocks premature centrosome separation after DNA damage ^39,40,42^ and may reflect ATM activity in regulating DNA damage-induced centrosome amplification ^30–32^. However, we and others have found that ciliogenesis is intact in C-NAP1-deficient RPE1 cells ^38,43–45^, albeit with some deficits having been noted in one study, potentially arising from culture conditions ^21^. Thus, the C-NAP1-dependent inter-centriolar localization of ATM is dispensable for cilium formation, arguing against this pool being the site from which ATM regulates ciliogenesis. Therefore, we next characterized the ciliary phenotype associated with ATM deficiency and asked at which stage of ciliogenesis ATM is required.

### CP110 removal is not affected by ATM loss

We then tested whether centriolar distal end functions known to be involved in ciliogenesis were impacted by ATM deficiency. Fig. 4F, G show that the removal of CP110 from the mother centriole during serum starvation, which is required to allow ciliogenesis ^46^, follows similar initial kinetics in ATM-deficient and wild-type cells. Given the known requirements for the distal appendages and multiple distal end components in ensuring efficient CP110 removal (reviewed in ^47^), this observation suggests that the CP110 removal step is largely preserved during cilium formation in cells that lack ATM, although some altered regulation is evident at later timepoints. This contrasts with the alterations of distal end regulation caused by loss of the actin motor protein myosin VI, which greatly impacts ciliogenesis through dysregulation of its interactor, OFD1, a CS protein that also interacts with the actin network ^48–50^. Interestingly, downregulation of miR-129-3p reduced ciliation levels by disrupting actin dynamics whilst impairing CP110 removal ^51^, another example that is distinct from the ATM-dependent ciliogenesis defect that we have observed.

We also confirmed that ATM-deficient cells underwent cell cycle arrest after serum starvation with normal kinetics (Fig. S3F, G), a control that concurs with long-established functions of ATM ^52^ and that excludes cell cycle dysregulation as a potential cause of the ciliation defect. Furthermore, we observed no significant decline in ciliary IFT88 after serum starvation of ATM-deficient cells (Fig. 4H, I), suggesting that the IFT apparatus is intact in those cilia that form. Together, the preservation of CP110 removal, cell cycle exit and ciliary IFT88 argues against a general failure of the canonical ciliogenesis machinery and instead points back to the abnormal actin and CS organization observed in ATM-deficient cells.

### Targeting actin dynamics rescues defective ciliogenesis in ATM-deficient cells

We therefore returned to the initial phenotype we had identified in ATM-deficient cells, i.e. abnormal peri-centrosomal actin accumulation, and tested whether this alteration is functionally responsible for the ciliary defect. Based on our idea that ATM-dependent actin accumulation impairs cilium formation, independently of its centrosome localisation and distal end CP110 protein removal, we tested the impact of pharmacological inhibitors of actin polymerization on ciliogenesis. In *ATM^−/−^* KO1 cells, ciliation frequency was restored to wild-type levels by treatment with either cytochalasin D or CK-666 (Fig. 5A, B). Cytochalasin D caps barbed actin ends and blocks filament elongation, and CK-666 inhibits Arp2/3-dependent branching specifically, so these drugs test the contribution of actin polymerization by two mechanistically distinct routes. Strikingly, the cilia that formed in ATM-deficient cells when actin polymerization was inhibited with these drugs showed correct localization of Smoothened in response to treatment with its agonist (Fig. 5C), demonstrating normal ciliary function. Cytochalasin D treatment led to 75 ± 13.8% of cilia having Smoothened in the ATM KO1 cells compared with 33 ± 7.2% in untreated cells, while wild-type cells showed Smoothened in 69 ± 2.2% of cilia. CK-666 treatment led to 83 ± 3.5% of cilia having Smoothened in the ATM KO1 cells compared with 68 ± 7.1% in wild-type cilia. Treatment with the actin inhibitors also reduced the abnormal accumulation of PCM1 in ATM-deficient cells (Fig. 5D), although this was not statistically significant. These observations show that inhibition of actin polymerization rescues the ciliogenesis defect in ATM knockout cells, suggesting that ATM regulates actin filament dynamics to allow cilium formation. Dysfunction in CS assembly and regulation is a plausible candidate for the underlying defect in ATM-deficient cells that impairs ciliation ^28^. For example, in a pancreatic ductal adenocarcinoma cell line, where ATM knockdown blocked a cisplatin-induced ciliogenesis that contributed to cisplatin resistance, a marked alteration in CS dynamics was also observed ^53^. Correct regulation of the CS protein OFD1 is required for ciliogenesis ^48^, and this protein is markedly sensitive to alterations in the actin branching network ^50^. PCM1 has previously been highlighted as a potential modulator of the actin nucleation capacity of centrosomes ^11^, although the interplay between ATM and the CS remains to be explored in detail.

**Figure 5.**
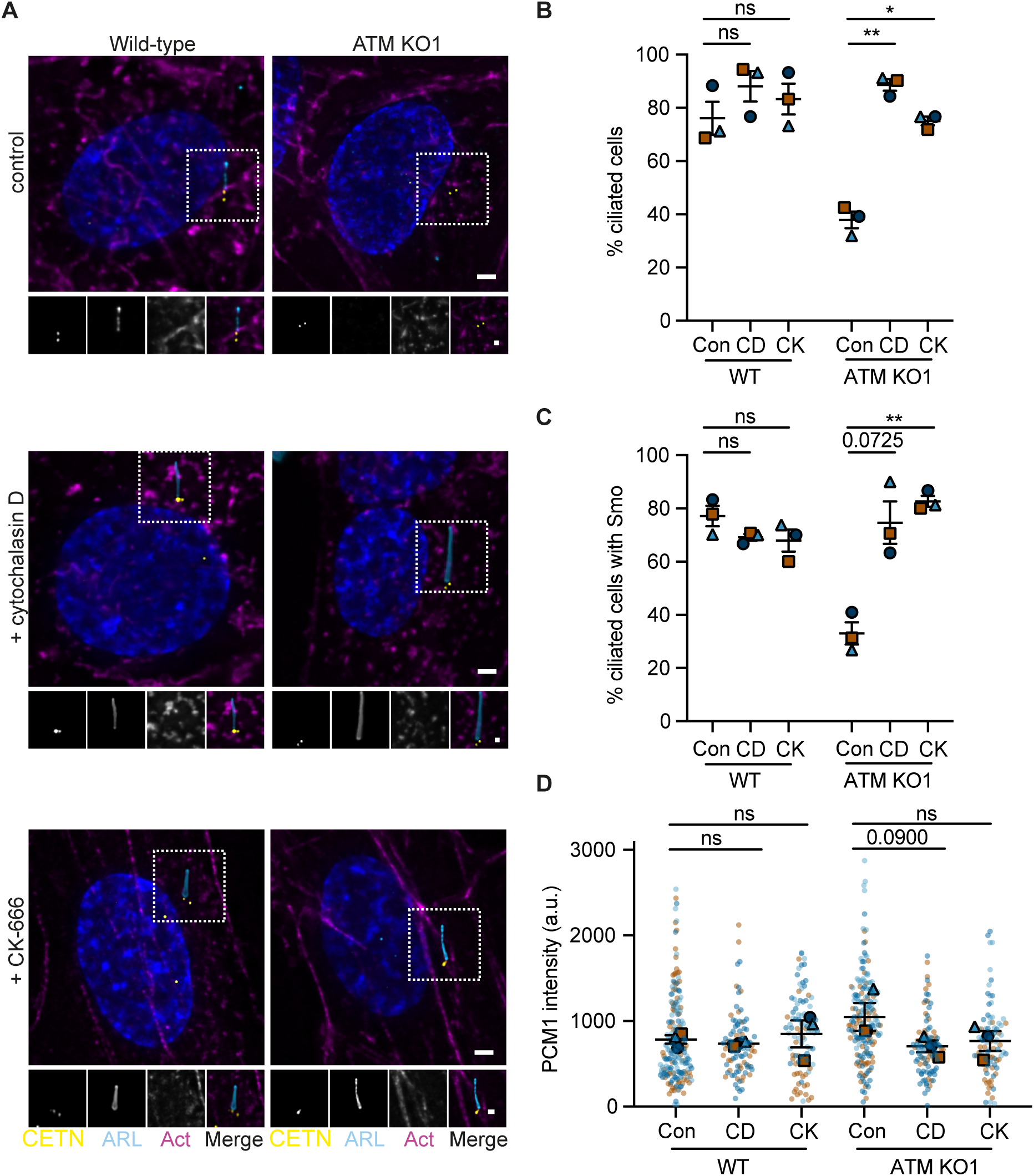
Actin inhibition rescues ciliogenesis in ATM-deficient cells A. Microscopy of cilia in wild-type and ATM KO1 cells serum starved for 48h in the continuous presence of 100nM cytochalasin D or 50µM CK-666, each diluted in DMSO, compared with vehicle control. Cilia were stained for ARL13B and basal bodies for centrin. Images are representative of 3 independent experiments. Scale bars: main images, 2µm; insets, 0.5µm. **B.** Quantitation of the proportion of ciliated cells from the experiments in **A.** Cilia were stained for ARL13B and basal bodies for centrin. Results are from three biological replicates, with orange, navy, and blue-coloured shapes representing different replicates. At least 30 cells were scored for each concentration. **C.** Quantitation of Smoothened recruitment to cilia in cells treated in **A.**, that were then treated with 500nM SAG for 5 h before fixation. Graphs show the percentage of ARL13B-positive cilia containing Smoothened. Results are from three biological replicates, with orange, navy, and blue-coloured shapes representing different replicates. At least 30 cells were scored in each of 3 separate experiments for each condition. **D.** Quantitation of satellite accumulation around the centrosome from the experiments in **A.**, expressed as the average intensity of PCM1 fluorescence (a.u.) within a 6 µm diameter circle centred on the CEP290 signal. Results are from three biological replicates, with orange, navy, and blue-coloured shapes representing different replicates. At least 25 centrosomes were measured per condition. Graphs show means + SEM and P values were calculated by paired two-tailed t-test; *, P < 0.05; **, P < 0.01; P > 0.1 was considered ns, not significant.

Taken together, our findings demonstrate a role for ATM in the control of primary ciliogenesis through the regulation of actin. In addition to the neurodevelopmental symptoms seen in ciliopathies, ciliary defects can have significant effects in multiple neurodegenerative diseases, reflecting ciliary roles in the maintenance and functioning of differentiated neurons (reviewed by ^54,55^. For example, spinocerebellar ataxia type 11 (SCA11) arises from a defect in primary cilia due to mutations in *TTBK2* that impact on cerebellar Purkinje neurons ^56,57^. In conditional mouse mutant models, cerebella deficient in Ttbk2 or the key ciliary transport protein, Ift88, showed similar degenerative phenotypes ^58^, although the authors noted differences in the kinetics of ciliary loss in these mice. That ciliation defects arising from distinct molecular causes, namely centriole distal end regulation through TTBK2 and axoneme extension via IFT88, could lead to similar neurodegenerative outcomes, suggests that the actin-dependent role we have defined for ATM in cilium maintenance and function could indicate a potential ciliary cause of A-T pathology.

## Materials and Methods

### Cell lines

hTERT-RPE1 cells (female, human epithelial cells immortalized with hTERT; ATCC) and derivative cell lines were cultured in DMEM-F12 medium supplemented with 10% foetal bovine serum (FBS) and 1% penicillin–streptomycin (pen-strep) and L-glutamine. The hTERT-RPE1 lines used were *C-NAP1* knockout and rescue lines ^38^; the *ATM* KO1 clone (^27^; a kind gift from B. Vogelstein, Johns Hopkins University); a clone in which both puromycin and hygromycin resistance markers had been knocked out ^59^. U2OS (female, human osteosarcoma epithelial; ATCC) and HEK293 cells (female, embryo-derived; ATCC) were cultured in DMEM supplemented with 10% FBS and 1% pen-strep. Apparently normal fibroblasts (17 year old, male; AG06234C; Coriell) and A-T fibroblasts (18 year old, male; GM05849D; Coriell) were cultured in DMEM-F12 medium supplemented with 15% FBS and 1% pen-strep and L-glutamine. Apparently normal (19 year old, female; GM07521; Coriell) and A-T (19 year old, female; GM01525; Coriell) lymphoblast cells were cultured in RPMI 1640 supplemented with 15% FBS and 1% pen-strep. All cells were incubated at 37°C and 5% CO2 and were tested monthly for mycoplasma contamination.

### Human induced pluripotent stem cell lines

The hiPSC cell line HPSI1013i kuxp_1 (ID: 96451) obtained from HipSci (ECACC) was used to differentiate control patient-derived cortical neurons. The derivation of iPSCs from control and A-T patient samples has been described ^60^. A-T patient-derived cortical neurons were generated from A-T hiPSC clone 530#18, which was obtained in-house from A-T fibroblasts of patient 530 (GM02530A, Coriell) using Cyto-Tune-iPSC 2.0 Sendai Reprogramming Kit, Thermo Scientific, A16517). hiPSCs were maintained in mTeSR Plus (100-0276, STEMCELL Technologies) and passaged every 3–5 days on reaching approximately 70% confluency.

### Induction of ciliogenesis and ionising radiation

To induce ciliogenesis, cells were serum starved in their respective culture medium containing 0.1% FBS. Where indicated, cells were irradiated with 5 Gy using a ¹³⁷Cs source at a dose rate of 7.5–7.7 Gy/min (Mainance Engineering).

### In vitro differentiation of cortical neurons

To induce cortical neuron differentiation, we followed a previously published protocol ^61,62^, based on forced expression of Neurogenin-2 (Ngn2) via lentiviral transduction. hiPSCs were dissociated using Accutase and plated at a density of 1.1 × 10⁵ cells/cm² on Matrigel-coated plates in mTeSR Plus supplemented with Y-27632 (10 µM, ADOOQ Bioscience). The following day, cells were transduced with lentiviral vectors pTet-O-Ngn2-puro and FUW-M2rtTA (Addgene #52047 and #20342) in mTeSR Plus. The day after, the medium was replaced with mTeSR Plus containing doxycycline (2 µg/mL, Sigma), and puromycin selection (1 µg/mL, Vinci-Adipogen) was initiated later the same day. Doxycycline was maintained throughout the differentiation protocol. On the next day (designated as day 0), the medium was switched to DMEM/F12 (Thermo Fisher Scientific, 11320-033) supplemented with Glutamine (2 mM, Euroclone), non-essential amino acids (10 mM, Biowest) and N2 supplement (1X, Thermo Fisher Scientific). At day 3, cells were replated onto poly-L-ornithine (Sigma)-coated coverslips at a density of 1.3 × 10⁵ cells/cm² in Neurobasal medium supplemented with Glutamine, B27 supplement (1X, Thermo Fisher Scientific), NT-3 (10 ng/mL; PeproTech), BDNF (10 ng/mL; PeproTech), laminin (10 µg/mL) and Y-27632. Half of the medium was replaced twice per week until day 14. Y-27632 was not added.

### Drug treatments

Smoothened agonist (SAG; MedChemExpress) was diluted from a 10mM stock made in DMSO and added to cells at 500nM to induce Smoothened localization. For drug treatments, 3×10^5^ cells were plated on a 35 mm cell culture dish the night prior to treatment. For ATM inhibition, cells were treated with 15 µM KU60019 (Absource) for 24 h prior to serum starvation and throughout the starvation period. To inhibit actin polymerisation, cells were serum starved in the presence of 100nM cytochalasin D or 50µM CK-666 (both Thermo Fisher Scientific), each diluted in DMSO.

### Transfections

For transient transfections, 8 × 10^5^ cells were seeded overnight in a 60 mm dish. 9µl of Lipofectamine 2000 (Thermo Fisher) was complexed with 3 µg of DNA (pcDNA3.1 parental vector, pcDNA3.1-Flag-His-ATM KD or pcDNA3.1-Flag-His-ATM WT ^29^ and 0.5 µg of pMaxGFP (Lonza) in 150 µL of Opti-MEM (Gibco) for 5 min and added dropwise to cells. After 24h, cells were serum starved for 24 or 48 hours, fixed with 4% PFA, permeabilized, and GFP-positive cells were counted for cilia.

For siRNA transfections, 3 × 10^5^ cells were seeded overnight on a 60mm cell culture dish. Cells were transfected with 40pmol of siRNA (Eurofins) with 4 µL of Lipofectamine 2000. Cells were allowed to recover for 24 hours, then serum starved for 24h or 48h.

### Genome editing

To generate the ATM KO2 line, 0.5µg of pSpCas9(BB)-2A-Puro (PX459) V2.0 (Genscript) containing sgRNAs directed against coding exons 3 (TGTGTTGAGGCTGATACATT) and 6 (AGTTGACAGCCAAAGTCTTG) of *ATM* was complexed with 6 µl of Lipofectamine 2000 and added dropwise to puromycin-sensitive RPE-1 cells ^59^. The cells were left for 48h and selected with 1 µg/mL of puromycin (Thermo Fisher) for 5 days. Single colonies were selected using cloning rings and screened by genomic PCR.

### Flow Cytometry

Cells were seeded at 4×10⁵ per 60 mm dish 24h before harvesting. Cells were cultured with 20µM 5-bromo-2’-deoxydine (BrdU) for 45 min, then harvested and then fixed with ice-cold 70% ethanol overnight. Fixed cells were washed twice in PBS, denatured in 2N HCl/0.5% Triton X-100 for 30 min at RT, and washed twice in PBS and once in PBS-T. Cells were incubated in anti-BrdU FITC antibody (1:50 in PBS-T/1% BSA) for 1h at room temperature in the dark, washed twice in PBS-T/ 1% BSA, and resuspended in 0.1 mg/ml RNase A/ 0.5 µg/ml DAPI for 30 min at room temperature. Samples were filtered through a 40µm strainer prior to flow cytometric analysis. Flow cytometry was performed on a FACS Canto A (Becton Dickinson, San Jose, CA) with BD FACS Diva Software version 8.0 and FCS express 4 was used for further analysis.

### Immunofluorescence microscopy

Cells were grown on coverslips and fixed with 100% methanol at −20**°**C for 10 min or 4% paraformaldehyde for 10 min at room temperature followed by permeabilization with 0.15% Triton X-100 in 1× PBS for 10 min. Cells were blocked in 2% BSA in 1× PBS before incubation in primary antibody for 1 h followed by 45 min incubation with fluorescently labelled secondary antibodies at 37°C. DNA was stained with DAPI. Sides were mounted in SlowFade Gold antifade (Invitrogen) and sealed with nail varnish. Cells were imaged on a Zeiss Axio Observer 7 at 40× or 63× magnification (NA 1.4). Images are presented as maximum intensity projections of z-stacks after deconvolution. Cells prepared for structured illumination microscopy were imaged on a Zeiss Elyra 7 using a 63× oil immersion objective (NA 1.4).

hiPSC-derived cortical neurons were cultured on Matrigel-coated (354277, Corning) glass coverslips in 24-well plates and analysed from day 14 of differentiation onwards. Images of hiPSC-derived cortical neurons were acquired on an Olympus widefield microscope with a 63× oil immersion objective (NA 1.42). Merged and individual channel images were exported as TIFF files.

### Ultrastructure Expansion Microscopy (U-ExM)

Cells grown on 12 mm coverslips were incubated in 2% acrylamide and 1.4% formaldehyde in 1× PBS for 3–5 h at 37°C, followed by gelation in monomer solution with TEMED and APS for 1 h at 37°C, as previously described ^63,64^. Denaturation was performed for 90 mins at 95°C. Gels were expanded with water overnight and the expansion factor of each gel was measured with a ruler. Gels were stained in a shaking incubation with primary and secondary antibodies for 3 hours at 37°C. Gels were imaged using ZEISS Axio Observer 7 at 100x magnification. Images are presented as maximum intensity projections of z-stacks after deconvolution.

### Immunoblotting

Cells were lysed in RIPA buffer for 20 min on ice. Lysates were centrifuged at 15,000 × g for 15 min at 4°C and the supernatant transferred to a fresh tube. Protein concentration was determined by Bradford assay on a Nanodrop 2000c spectrophotometer. For SDS-PAGE, 30 µg of whole cell lysate was combined with 4× sample buffer containing 1 mM DTT and boiled at 95°C for 10 min. Proteins were resolved on 8% SDS-polyacrylamide gels and transferred to nitrocellulose membrane by wet transfer for 1.5 h at 400 mA. Membranes were blocked and incubated in primary antibody for 1 h at room temperature and in secondary antibody for 1 h at room temperature, both in 5% milk, and detected using ECL (Pierce).

### Antibodies

The following primary antibodies were used: acetylated tubulin (T6793, Millipore Sigma, 1:1000 for IF, ARL13B (17711-1-AP, ProteinTech, 1:1000 for IF), ARL13B (sc515784, Santa Cruz, 1:1000 for IF), ATM (27156-1-AP, ProteinTech 1:1000 for IF, 1:100 for U-ExM), ATM (ab17995, Abcam, 1:1000 for WB), FITC anti-BrdU (364104, Bio-Legend, 1:100 for FC), anti-Calbindin (214006 Synaptic Systems), Centrin (04-1624, Millipore Sigma, 1:1000 for IF), Centrin-3 (15811-1-AP, ProteinTech, 1:1000 for IF), Centrin-3 (M013E6, Abnova, 1:1000 for IF), Cep135 (Ab75005, Abcam, 1:1000), Cep290 (1C3G10, In-house, 1:1000 for IF), C-Nap1 (6F2C8, In-house, 1:1000 for IF), Cp110 (12780-1-AP, ProteinTech, 1:1000 for IF), IFT88 (13967-1-AP, ProteinTech, 1:100 for IF), PCM1 (19856-1-AP, ProteinTech, 1:500 for IF), Phalloidin (8953S, Cell Signalling Technology, 1:100 for IF), Phospho-ATM (10H11.E12, Millipore, 1:1000 for IF),Phospho-H2AX (Ab2893, Abcam, 1:1000 for IF), Smoothened (sc-166685, Santa Cruz, 1:100 for IF), α-tubulin (AA345-GP, ABCD, 1:250 for U-ExM), β-tubulin (AA344-GP, ABCD, 1:250 for U-ExM).

Secondary antibodies were as follow: Alexa 594 Guinea pig (A11076, Thermo Fisher Scientific, 1:400 for U-ExM), Alexa 488 Mouse (715-545-150, Jackson, 1:1000 for IF, Cy5 Mouse (115-176-003, Jackson, 1:500 for IF), DyLight 594 Mouse, 715-515-150, Jackson, 1:1000 for IF), Alexa 488 Rabbit, 711-546-152, Jackson, 1:1000 for IF, 1: 400 for U-ExM), Alexa 594 Rabbit, 711-586-15, Jackson, 1:1000 for IF), Cy5 Rabbit (111-176-003, Jackson, 1:500 for IF), HRP Rabbit (111-035-144, Jackson, 1:1000 for WB), Alexa 488 anti-Chicken A-11039 (Invitrogen), Alexa647 anti-Rabbit A31573 (Thermo Fisher), Alexa 647 anti-Mouse A31517 (Thermo Fisher), Cy3 anti-Mouse 115-165-146 (Jackson ImmunoResearch), Cy3 anti-Rabbit 111-165-144 (Jackson ImmunoResearch).

### Quantification and statistical analyses

Microscopy image acquisition and quantification was performed in Zen (Zeiss). Whole cell actin was quantified using Python 3.11 using napari 0.10.0, with CZI files read using bioio and bioio-czi. Cells were segmented automatically with Cellpose 4.2.1 using the phalloidin channel to define the cell body and the DAPI channel to identify nuclei. Before segmentation, images were downsampled so that cells were approximately 90 pixels in diameter, and the masks were upsampled to the original resolution by nearest-neighbour. Objects touching the image border, objects smaller than 200 µm², and objects containing less than 20 µm² of nuclear signal defined by Otsu thresholding of the Gaussian-filtered DAPI channel were excluded. All segmentations were inspected visually, and incorrectly segmented cells were corrected or removed manually. Background was defined as the mean intensity of cell-free regions more than 5 µm from any cell or phalloidin-positive area. F-actin levels were expressed as the background-corrected mean phalloidin intensity per cell (mean cell intensity minus mean background intensity).

Flow cytometry data were analysed in FCS Express 4. Immunoblot analysis was performed with Fiji ^65^. Graphing and statistical analyses were performed in Prism 11 (GraphPad).

## Acknowledgements

This work originated during a Scientific Exchange funded by the Swiss National Science Foundation under grant IZSEZ0_203806 to P.G. This publication has emanated from research conducted with the financial support of Taighde Éireann/ Research Ireland under grant number 23/FFP-A/11620. G.B. is supported by an ERC grant (TOPOMECH) to M.F. We thank Brian McStay and Peng Wu (University of Galway) and Bert Vogelstein (Johns Hopkins University) for cell lines. The authors acknowledge the facilities, scientific and technical assistance from the University of Galway Technology Services Directorate Flow Cytometry and Light Microscopy Cores.

## Author contributions

Conceptualization, R.M.K., C.G.M.; Methodology, R.M.K., S.O.N., G.B., M.F., P.G., V.H. and C.G.M.; Formal Analysis, R.M.K., C.G.M.; Investigation, R.M.K., S.O.N., G.B., C.G.M.; Writing – Original Draft, R.M.K., C.G.M.; Writing – Review & Editing, R.M.K., S.O.N., G.B., M.F., P.G., V.H. and C.G.M.; Visualization, R.M.K., C.G.M.; Supervision, M.F., P.G., V.H. and C.G.M.; Funding Acquisition, M.F., P.G., V.H. and C.G.M.

## Supplementary Figures

**Figure S1.**
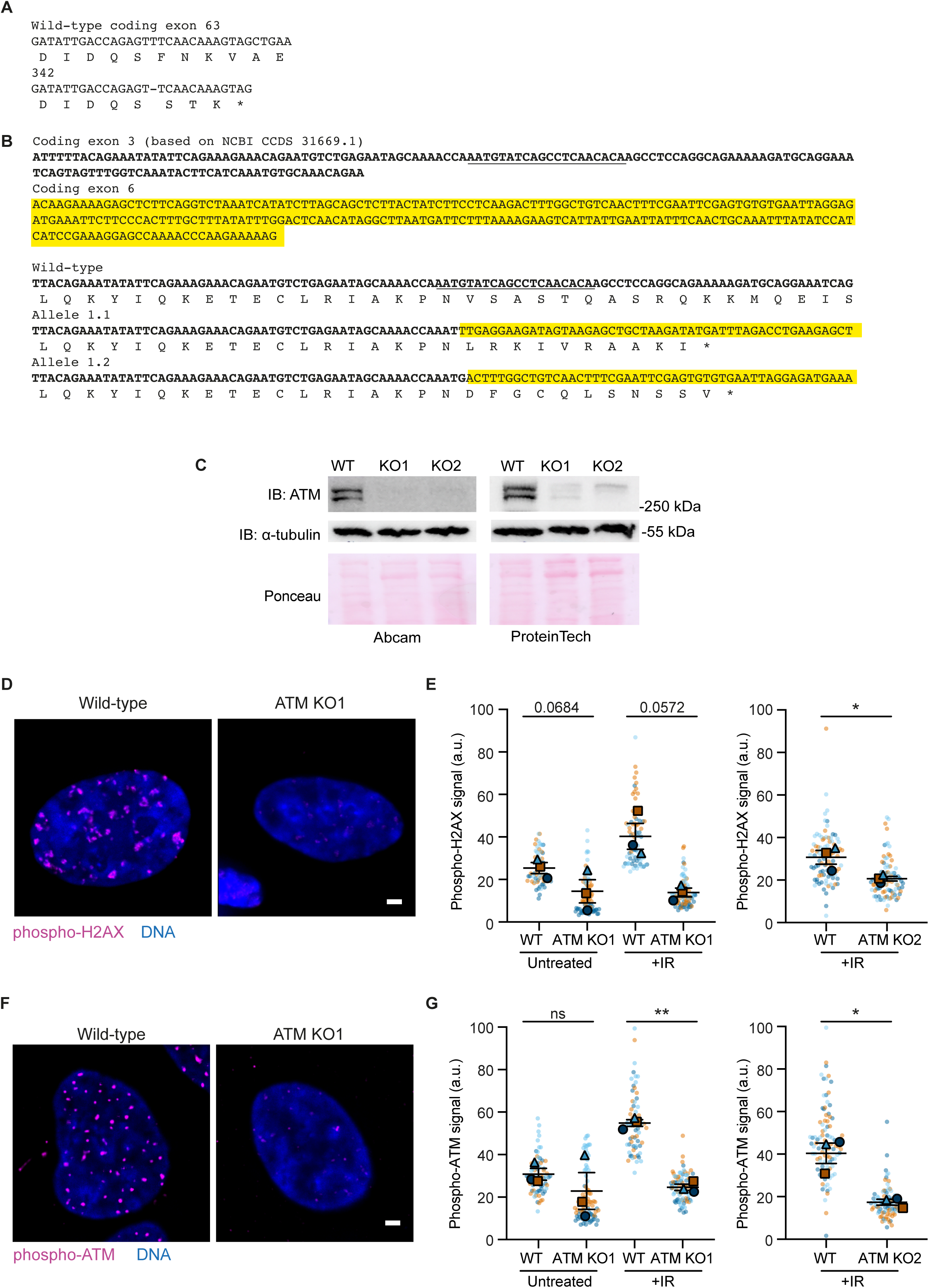
Generation of ATM-deficient hTERT-RPE1 cells by genome editing. Sequence analysis of ATM genomic locus and cDNA confirms disruption of the gene by genome editing. **A.** ATM KO1 (Cook et al., 2022) contains a homozygous indel in ATM coding exon 63, leading to a premature stop codon, as shown in the predicted translation. **B.** ATM KO2 was generated by editing of coding exons 3 (bold) and 6 (yellow highlighting), leading to heterozygous deletion of intervening regions and the generation of premature stop codons in both alleles, as shown in the predicted translations. CRISPR guide sequences are underlined. **C.** Immunoblot of ATM using Abcam and ProteinTech antibodies which target different epitopes of ATM in wild-type, ATM KO1 and ATM KO2 cells Whole cell lysates were loaded at 30 µg per lane. Ponceau S staining of the membrane and α-tubulin is shown as a loading control. **D., E.** Immunofluorescence microscopy and quantitation of H2AX phosphorylated on Ser139 (γ-H2AX) in wild-type, ATM KO1 and ATM KO2 cells fixed 30 min after exposure to 5 Gy from a ^137^Cs source. Results are from three biological replicates, with orange, navy, and blue-coloured shapes representing different replicates. At least 20 cells were scored in each of 3 separate experiments for each condition. Scale bar: 2µm. **F., G.** Immunofluorescence microscopy and quantitation of ATM autophosphorylated on Ser1981 (phospho-ATM) in wild-type, ATM KO1 and ATM KO2 cells fixed 30 min after exposure to 5 Gy from a 137Cs source. Each point represents the integrated fluorescence intensity (a.u.) within a DAPI stained nucleus. Results are from three biological replicates, with orange, navy, and blue-coloured shapes representing different replicates. At least 20 cells were scored in each of 3 separate experiments for each condition. Graphs show means + SEM and P values were calculated by paired two-tailed t-test; *, P < 0.05; **, P < 0.01; P > 0.1 was considered ns, not significant.

**Figure S2.**
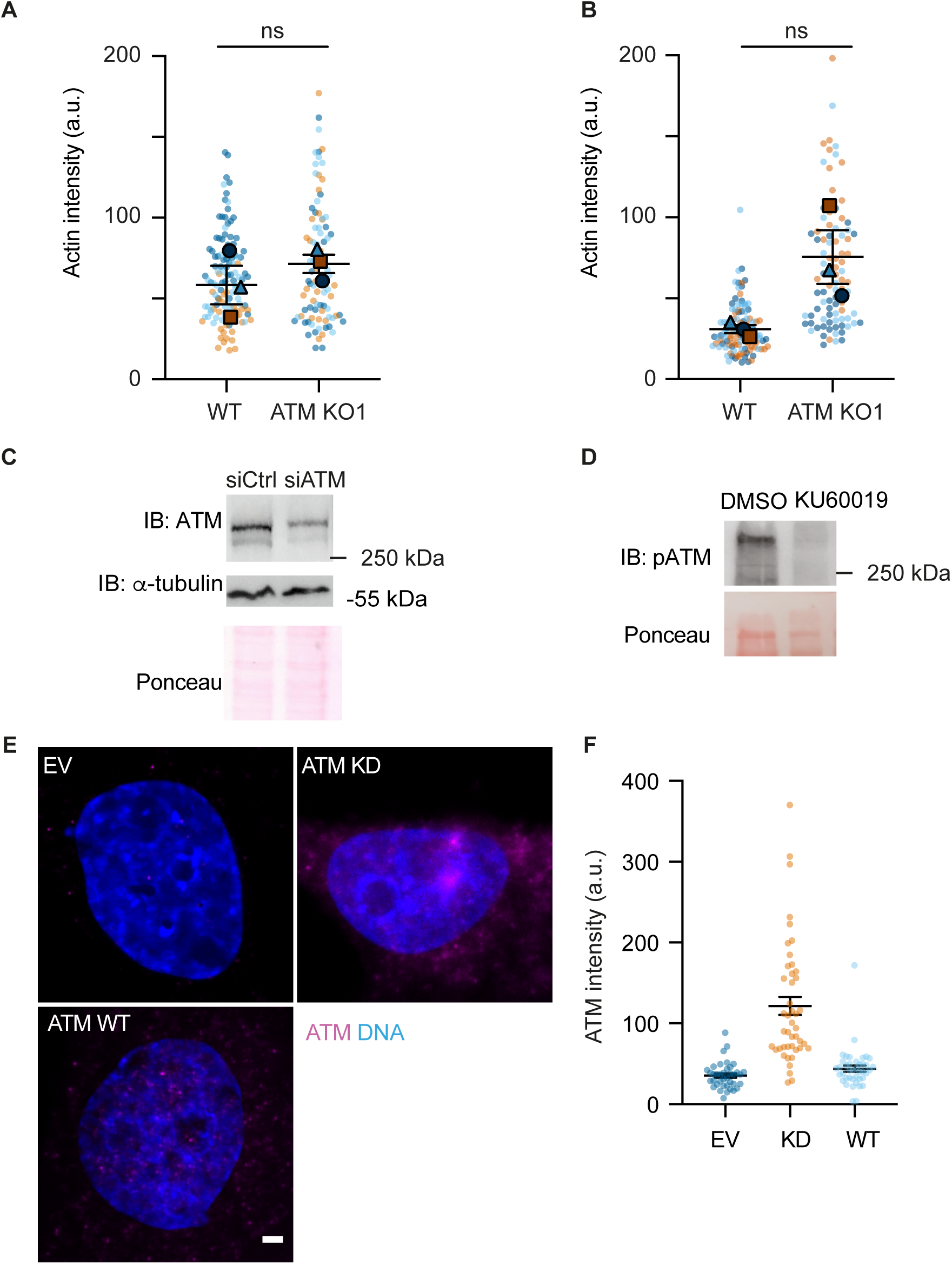
Confirmation of siRNA knockdown and rescue expression of ATM. **A.** Quantitation of whole-cell F-actin in cycling cells expressed as background corrected average intensity of phalloidin fluorescence (a.u.). Cells were segmented using CellPose. Results are from three biological replicates, with orange, navy, and blue-coloured shapes representing different replicates. At least 20 cells were measured per condition. **B.** Quantitation of whole-cell F-actin in serum-starved cells expressed as background corrected average intensity of phalloidin fluorescence (a.u.). Cells were segmented using CellPose. Results are from three biological replicates, with orange, navy, and blue-coloured shapes representing different replicates. At least 20 cells were measured per condition. **C.** Immunoblot of ATM in RPE1 cells transfected with 40pmol of non-targeting control siRNA or ATM-targeting siRNA and harvested 72h after transfection. Whole cell lysates were loaded at 30 µg per lane. Ponceau S staining of the membrane and α-tubulin is shown as a loading control. Quantitation with Fiji indicated 54% reduction in ATM when normalized to α-tubulin. **D.** Immunoblot of ATM autophosphorylated on Ser1981 in RPE1 cells treated with 0.1% DMSO or 15 µM KU60019 for 48h and harvested 30 min after 5 Gy from a 137Cs source. Whole cell lysates were loaded at 30 µg per lane. Ponceau S staining of the membrane is shown as a loading control. **E., F.** Immunofluorescence microscopy and quantitation of ATM in A-T fibroblasts (GM05823) transiently transfected with 3µg of pcDNA3.1(+) Flag-His-ATM WT or Flag-His-ATM KD, together with 2.5µg of pMaxGFP, and fixed 72h later. Only GFP-positive cells were measured, as in Fig. 3E. Each point represents the average fluorescence intensity (a.u.) within a DAPI stained nucleus. 20 nuclei were measured per condition across 3 independent experiments. Graphs show means + SEM of 3 independent experiments. P values were calculated by paired two-tailed t-test. P > 0.1 was considered ns, not significant.

**Figure S3.**
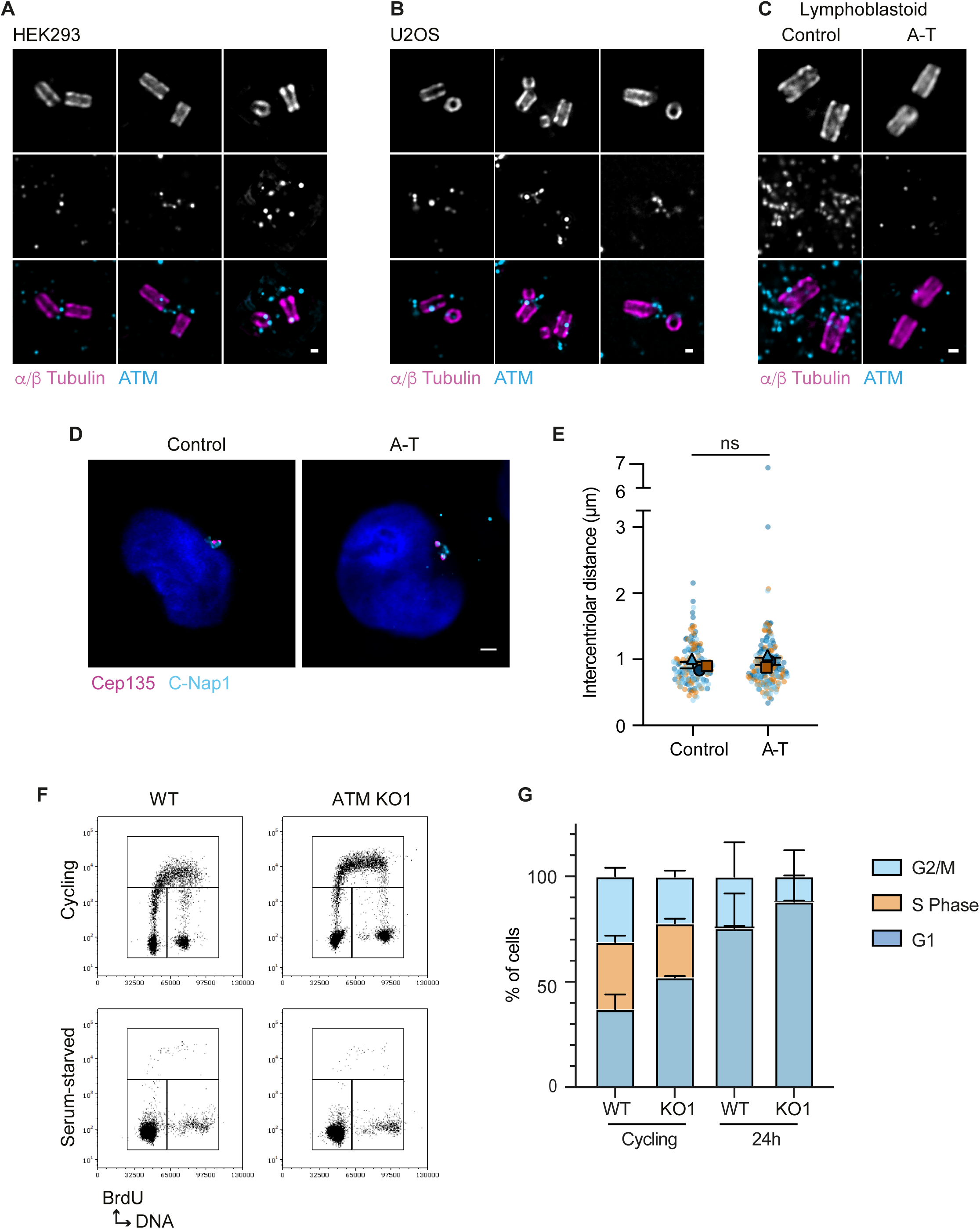
Localization of ATM and phenotypic characterization of ATM-deficient cells. U-ExM visualization of ATM in cycling **A.** HEK293, **B.** U2OS and **C.** apparently normal (control) and A-T fibroblast cells. α/β-tubulin marks the centrioles. Scale bar is 0.5 µm. **D.** Microscopy of centrioles and the centriole linker in apparently normal and A-T lymphoblasts. Scale bar, 2 µm. **E.** Quantitation of G1 inter-centriole distances in apparently normal and A-T lymphoblasts. Distance was calculated by measuring between Cep135 dots in G1 centrioles only. Graph shows mean + SEM of 3 independent experiments in which at least 40 cells were quantitated. ns, not significant, as determined by paired two-tailed t-test. P > 0.1 was considered ns, not significant. **F.** Flow cytometry analysis of cell cycle distributions in wild-type and ATM KO1 RPE1 cells growing asynchronously in 10% FBS at 0 and 24, after transfer to medium containing 0.1% FBS. 20µM BrdU was added for 45 min before harvest, and fixed cells were labelled with FITC-conjugated anti-BrdU to identify cells in S phase. DNA was labelled with DAPI. **G.** Quantitation of cell cycle distributions after serum starvation as in **F.** Bar chart shows means + SEM of 3 independent experiments.

## References

1. Lee, J.H., and Paull, T.T. (2021). Cellular functions of the protein kinase ATM and their relevance to human disease. Nat Rev Mol Cell Biol 22, 796–814. 10.1038/s41580-021-00394-2.

2. McKinnon, P.J. (2012). ATM and the molecular pathogenesis of ataxia telangiectasia. Annu Rev Pathol 7, 303–321. 10.1146/annurev-pathol-011811-132509.

3. Shiloh, Y., and Ziv, Y. (2013). The ATM protein kinase: regulating the cellular response to genotoxic stress, and more. Nat Rev Mol Cell Biol 14, 197–210. 10.1038/nrm3546.

4. Li, J., Han, Y.R., Plummer, M.R., and Herrup, K. (2009). Cytoplasmic ATM in neurons modulates synaptic function. Curr Biol 19, 2091–2096. 10.1016/j.cub.2009.10.039.

5. Kozlov, S.V., Waardenberg, A.J., Engholm-Keller, K., Arthur, J.W., Graham, M.E., and Lavin, M. (2016). Reactive Oxygen Species (ROS)-Activated ATM-Dependent Phosphorylation of Cytoplasmic Substrates Identified by Large-Scale Phosphoproteomics Screen. Mol Cell Proteomics 15, 1032–1047. 10.1074/mcp.M115.055723.

6. Valentin-Vega, Y.A., Maclean, K.H., Tait-Mulder, J., Milasta, S., Steeves, M., Dorsey, F.C., Cleveland, J.L., Green, D.R., and Kastan, M.B. (2012). Mitochondrial dysfunction in ataxia-telangiectasia. Blood 119, 1490–1500. 10.1182/blood-2011-08-373639.

7. Yeo, A.J., Chong, K.L., Gatei, M., Zou, D., Stewart, R., Withey, S., Wolvetang, E., Parton, R.G., Brown, A.D., Kastan, M.B., et al. (2021). Impaired endoplasmic reticulum-mitochondrial signaling in ataxia-telangiectasia. iScience 24, 101972. 10.1016/j.isci.2020.101972.

8. Zhang, J., Tripathi, D.N., Jing, J., Alexander, A., Kim, J., Powell, R.T., Dere, R., Tait-Mulder, J., Lee, J.H., Paull, T.T., et al. (2015). ATM functions at the peroxisome to induce pexophagy in response to ROS. Nat Cell Biol 17, 1259–1269. 10.1038/ncb3230.

9. Bastianello, G., Porcella, G., Beznoussenko, G.V., Kidiyoor, G., Ascione, F., Li, Q., Cattaneo, A., Matafora, V., Disanza, A., Quarto, M., et al. (2023). Cell stretching activates an ATM mechano-transduction pathway that remodels cytoskeleton and chromatin. Cell reports 42, 113555. 10.1016/j.celrep.2023.113555.

10. Lang, L., Hou, Y., Chen, Y., Tu, G., Tao, J., Yang, D., Xi, L., Fu, L., Sun, K., Yin, J., et al. (2018). ATM-Mediated Phosphorylation of Cortactin Involved in Actin Polymerization Promotes Breast Cancer Cells Migration and Invasion. Cell Physiol Biochem 51, 2972–2988. 10.1159/000496048.

11. Farina, F., Gaillard, J., Guerin, C., Coute, Y., Sillibourne, J., Blanchoin, L., and Thery, M. (2016). The centrosome is an actin-organizing centre. Nat Cell Biol 18, 65–75. 10.1038/ncb3285.

12. Inoue, D., Obino, D., Pineau, J., Farina, F., Gaillard, J., Guerin, C., Blanchoin, L., Lennon-Dumenil, A.M., and Thery, M. (2019). Actin filaments regulate microtubule growth at the centrosome. EMBO J 38, e99630. 10.15252/embj.201899630.

13. Wang, L., and Dynlacht, B.D. (2018). The regulation of cilium assembly and disassembly in development and disease. Development 145, dev151407. 10.1242/dev.151407.

14. Nachury, M.V., and Mick, D.U. (2019). Establishing and regulating the composition of cilia for signal transduction. Nat Rev Mol Cell Biol 20, 389–405. 10.1038/s41580-019-0116-4.

15. Drummond, M.L., Li, M., Tarapore, E., Nguyen, T.T.L., Barouni, B.J., Cruz, S., Tan, K.C., Oro, A.E., and Atwood, S.X. (2018). Actin polymerization controls cilia-mediated signaling. J Cell Biol 217, 3255–3266. 10.1083/jcb.201703196.

16. Smith, C.E.L., Lake, A.V.R., and Johnson, C.A. (2020). Primary Cilia, Ciliogenesis and the Actin Cytoskeleton: A Little Less Resorption, A Little More Actin Please. Front Cell Dev Biol 8, 622822. 10.3389/fcell.2020.622822.

17. Hoffman, H.K., and Prekeris, R. (2022). Roles of the actin cytoskeleton in ciliogenesis. J Cell Sci 135, jcs259030. 10.1242/jcs.259030.

18. Cheng, H., Kao, Y.L., Chen, T., Sharma, L., Yang, W.T., Chuang, Y.C., Huang, S.H., Lin, H.R., Huang, Y.S., Kao, C.L., et al. (2023). Actin filaments form a size-dependent diffusion barrier around centrosomes. EMBO Rep 24, e54935. 10.15252/embr.202254935.

19. Prosser, S.L., and Pelletier, L. (2020). Centriolar satellite biogenesis and function in vertebrate cells. J Cell Sci 133, jcs239566. 10.1242/jcs.239566.

20. Wang, L., Lee, K., Malonis, R., Sanchez, I., and Dynlacht, B.D. (2016). Tethering of an E3 ligase by PCM1 regulates the abundance of centrosomal KIAA0586/Talpid3 and promotes ciliogenesis. Elife 5, e12950. 10.7554/eLife.12950.

21. Ryu, S., Ko, D., Shin, B., and Rhee, K. (2024). The intercentriolar fibers function as docking sites of centriolar satellites for cilia assembly. J Cell Biol 223, e202105065. 10.1083/jcb.202105065.

22. Tollenaere, M.A., Mailand, N., and Bekker-Jensen, S. (2015). Centriolar satellites: key mediators of centrosome functions. Cell Mol Life Sci 72, 11–23. 10.1007/s00018-014-1711-3.

23. Hall, E.A., Kumar, D., Prosser, S.L., Yeyati, P.L., Herranz-Perez, V., Garcia-Verdugo, J.M., Rose, L., McKie, L., Dodd, D.O., Tennant, P.A., et al. (2023). Centriolar satellites expedite mother centriole remodeling to promote ciliogenesis. eLife 12, e79299. 10.7554/eLife.79299.

24. Odabasi, E., Gul, S., Kavakli, I.H., and Firat-Karalar, E.N. (2019). Centriolar satellites are required for efficient ciliogenesis and ciliary content regulation. EMBO Rep 20, e47723. 10.15252/embr.201947723.

25. Braun, D.A., and Hildebrandt, F. (2017). Ciliopathies. Cold Spring Harb Perspect Biol 9, a028191. 10.1101/cshperspect.a028191.

26. Reiter, J.F., and Leroux, M.R. (2017). Genes and molecular pathways underpinning ciliopathies. Nat Rev Mol Cell Biol 18, 533–547. 10.1038/nrm.2017.60.

27. Cook, A.L., Wyhs, N., Sur, S., Ptak, B., Popoli, M., Dobbyn, L., Papadopoulos, T., Bettegowda, C., Papadopoulos, N., Vogelstein, B., et al. (2022). An isogenic cell line panel for sequence-based screening of targeted anticancer drugs. iScience 25, 104437. 10.1016/j.isci.2022.104437.

28. Begar, E., Seyrek, E., Yilmaz-Karaoglu, S., Arslanhan, M.D., Odabasi, E., and Firat-Karalar, E.N. (2026). Centriolar satellites assemble via a hierarchical pathway driven by PCM1 multimerization. J Cell Biol 225, e202509238. 10.1083/jcb.202509238.

29. Canman, C.E., Lim, D.S., Cimprich, K.A., Taya, Y., Tamai, K., Sakaguchi, K., Appella, E., Kastan, M.B., and Siliciano, J.D. (1998). Activation of the ATM kinase by ionizing radiation and phosphorylation of p53. Science 281, 1677–1679. 10.1126/science.281.5383.1677.

30. Dodson, H., Bourke, E., Jeffers, L.J., Vagnarelli, P., Sonoda, E., Takeda, S., Earnshaw, W.C., Merdes, A., and Morrison, C. (2004). Centrosome amplification induced by DNA damage occurs during a prolonged G2 phase and involves ATM. EMBO J 23, 3864–3873. 10.1038/sj.emboj.7600393

31. Bourke, E., Dodson, H., Merdes, A., Cuffe, L., Zachos, G., Walker, M., Gillespie, D., and Morrison, C.G. (2007). DNA damage induces Chk1-dependent centrosome amplification. EMBO Rep 8, 603–609. 10.1038/sj.embor.7400962.

32. Loffler, H., Bochtler, T., Fritz, B., Tews, B., Ho, A.D., Lukas, J., Bartek, J., and Kramer, A. (2007). DNA damage-induced accumulation of centrosomal Chk1 contributes to its checkpoint function. Cell Cycle 6, 2541–2548. 10.4161/cc.6.20.4810

33. Smith, E., Dejsuphong, D., Balestrini, A., Hampel, M., Lenz, C., Takeda, S., Vindigni, A., and Costanzo, V. (2009). An ATM- and ATR-dependent checkpoint inactivates spindle assembly by targeting CEP63. Nat Cell Biol 11, 278–285. 10.1038/ncb1835.

34. Brown, N., and Costanzo, V. (2009). An ATM and ATR dependent pathway targeting centrosome dependent spindle assembly. Cell Cycle 8, 1997–2001. 10.4161/cc.8.13.8987.

35. Fan, G., Sun, L., Meng, L., Hu, C., Wang, X., Shi, Z., Hu, C., Han, Y., Yang, Q., Cao, L., et al. (2021). The ATM and ATR kinases regulate centrosome clustering and tumor recurrence by targeting KIFC1 phosphorylation. Nat Commun 12, 20. 10.1038/s41467-020-20208-x.

36. Oricchio, E., Saladino, C., Iacovelli, S., Soddu, S., and Cundari, E. (2006). ATM is activated by default in mitosis, localizes at centrosomes and monitors mitotic spindle integrity. Cell Cycle 5, 88–92. 10.4161/cc.5.1.2269.

37. Zhang, S., Hemmerich, P., and Grosse, F. (2007). Centrosomal localization of DNA damage checkpoint proteins. Journal of cellular biochemistry 101, 451–465. 10.1002/jcb.21195.

38. Flanagan, A.M., Stavenschi, E., Basavaraju, S., Gaboriau, D., Hoey, D.A., and Morrison, C.G. (2017). Centriole splitting caused by loss of the centrosomal linker protein C-NAP1 reduces centriolar satellite density and impedes centrosome amplification. Mol Biol Cell 28, 736–745. 10.1091/mbc.E16-05-0325.

39. Fletcher, L., Cerniglia, G.J., Nigg, E.A., Yend, T.J., and Muschel, R.J. (2004). Inhibition of centrosome separation after DNA damage: a role for Nek2. Radiat Res 162, 128–135.

40. Zhang, W., Fletcher, L., and Muschel, R.J. (2005). The role of Polo-like kinase 1 in the inhibition of centrosome separation after ionizing radiation. J Biol Chem 280, 42994–42999.

41. Fry, A.M., Mayor, T., Meraldi, P., Stierhof, Y.D., Tanaka, K., and Nigg, E.A. (1998). C-Nap1, a novel centrosomal coiled-coil protein and candidate substrate of the cell cycle-regulated protein kinase Nek2. J Cell Biol 141, 1563–1574.

42. Mardin, B.R., Agircan, F.G., Lange, C., and Schiebel, E. (2011). Plk1 controls the Nek2A-PP1gamma antagonism in centrosome disjunction. Curr Biol 21, 1145–1151. 10.1016/j.cub.2011.05.047.

43. Graser, S., Stierhof, Y.D., Lavoie, S.B., Gassner, O.S., Lamla, S., Le Clech, M., and Nigg, E.A. (2007). Cep164, a novel centriole appendage protein required for primary cilium formation. J Cell Biol 179, 321–330.

44. Mazo, G., Soplop, N., Wang, W.J., Uryu, K., and Tsou, M.B. (2016). Spatial Control of Primary Ciliogenesis by Subdistal Appendages Alters Sensation-Associated Properties of Cilia. Dev Cell 39, 424–437. 10.1016/j.devcel.2016.10.006.

45. Panic, M., Hata, S., Neuner, A., and Schiebel, E. (2015). The centrosomal linker and microtubules provide dual levels of spatial coordination of centrosomes. PLoS Genet 11, e1005243. 10.1371/journal.pgen.1005243.

46. Spektor, A., Tsang, W.Y., Khoo, D., and Dynlacht, B.D. (2007). Cep97 and CP110 suppress a cilia assembly program. Cell 130, 678–690. 10.1016/j.cell.2007.06.027.

47. Xie, S., Naslavsky, N., and Caplan, S. (2024). Emerging insights into CP110 removal during early steps of ciliogenesis. J Cell Sci 137. 10.1242/jcs.261579.

48. Tang, Z., Lin, M.G., Stowe, T.R., Chen, S., Zhu, M., Stearns, T., Franco, B., and Zhong, Q. (2013). Autophagy promotes primary ciliogenesis by removing OFD1 from centriolar satellites. Nature 502, 254–257. 10.1038/nature12606.

49. Magistrati, E., Maestrini, G., Nino, C.A., Lince-Faria, M., Beznoussenko, G., Mironov, A., Maspero, E., Bettencourt-Dias, M., and Polo, S. (2022). Myosin VI regulates ciliogenesis by promoting the turnover of the centrosomal/satellite protein OFD1. EMBO Rep 23, e54160. 10.15252/embr.202154160.

50. Cao, M., Zou, X., Li, C., Lin, Z., Wang, N., Zou, Z., Ye, Y., Seemann, J., Levine, B., Tang, Z., and Zhong, Q. (2023). An actin filament branching surveillance system regulates cell cycle progression, cytokinesis and primary ciliogenesis. Nat Commun 14, 1687. 10.1038/s41467-023-37340-z.

51. Cao, J., Shen, Y., Zhu, L., Xu, Y., Zhou, Y., Wu, Z., Li, Y., Yan, X., and Zhu, X. (2012). miR-129-3p controls cilia assembly by regulating CP110 and actin dynamics. Nat Cell Biol 14, 697–706. 10.1038/ncb2512.

52. Xu, Y., and Baltimore, D. (1996). Dual roles of ATM in the cellular response to radiation and in cell growth control. Genes Dev 10, 2401–2410. 10.1101/gad.10.19.2401.

53. Chao, Y.Y., Huang, B.M., Peng, I.C., Lee, P.R., Lai, Y.S., Chiu, W.T., Lin, Y.S., Lin, S.C., Chang, J.H., Chen, P.S., et al. (2022). ATM- and ATR-induced primary ciliogenesis promotes cisplatin resistance in pancreatic ductal adenocarcinoma. J Cell Physiol 237, 4487–4503. 10.1002/jcp.30898.

54. Serpieri, V., D’Abrusco, F., and Valente, E.M. (2025). The relevance of primary cilia in neurological disorders. Lancet Neurol 24, 763–775. 10.1016/S1474-4422(25)00226-1.

55. Sahin, U., and Firat-Karalar, E.N. (2026). The centrosome-cilium-centriolar satellite axis in neurodegenerative diseases. EMBO Rep 27, 4624–4652. 10.1038/s44319-026-00877-3.

56. Goetz, S.C., Liem, K.F., Jr., and Anderson, K.V. (2012). The spinocerebellar ataxia-associated gene Tau tubulin kinase 2 controls the initiation of ciliogenesis. Cell 151, 847–858. 10.1016/j.cell.2012.10.010.

57. Bowie, E., Norris, R., Anderson, K.V., and Goetz, S.C. (2018). Spinocerebellar ataxia type 11-associated alleles of Ttbk2 dominantly interfere with ciliogenesis and cilium stability. PLoS Genet 14, e1007844. 10.1371/journal.pgen.1007844.

58. Bowie, E., and Goetz, S.C. (2020). TTBK2 and primary cilia are essential for the connectivity and survival of cerebellar Purkinje neurons. Elife 9, e51166. 10.7554/eLife.51166.

59. Giemza, K., Mangan, H., and McStay, B. (2026). Chromosomal requirements for formation of multivalent human nucleoli. Genes Dev 40, 1818–1824 10.1101/gad.354012.126.

60. Corti, A., Sota, R., Dugo, M., Calogero, R.A., Terragni, B., Mantegazza, M., Franceschetti, S., Restelli, M., Gasparini, P., Lecis, D., et al. (2019). DNA damage and transcriptional regulation in iPSC-derived neurons from Ataxia Telangiectasia patients. Sci Rep 9, 651. 10.1038/s41598-018-36912-0.

61. Fernandopulle, M.S., Prestil, R., Grunseich, C., Wang, C., Gan, L., and Ward, M.E. (2018). Transcription Factor-Mediated Differentiation of Human iPSCs into Neurons. Curr Protoc Cell Biol 79, e51. 10.1002/cpcb.51.

62. Zhang, Y., Pak, C., Han, Y., Ahlenius, H., Zhang, Z., Chanda, S., Marro, S., Patzke, C., Acuna, C., Covy, J., et al. (2013). Rapid single-step induction of functional neurons from human pluripotent stem cells. Neuron 78, 785–798. 10.1016/j.neuron.2013.05.029.

63. Gambarotto, D., Hamel, V., and Guichard, P. (2021). Ultrastructure expansion microscopy (U-ExM). Methods Cell Biol 161, 57–81. 10.1016/bs.mcb.2020.05.006.

64. Gambarotto, D., Zwettler, F.U., Le Guennec, M., Schmidt-Cernohorska, M., Fortun, D., Borgers, S., Heine, J., Schloetel, J.G., Reuss, M., Unser, M., et al. (2019). Imaging cellular ultrastructures using expansion microscopy (U-ExM). Nature Methods 16, 71–74. 10.1038/s41592-018-0238-1.

65. Schindelin, J., Arganda-Carreras, I., Frise, E., Kaynig, V., Longair, M., Pietzsch, T., Preibisch, S., Rueden, C., Saalfeld, S., Schmid, B., et al. (2012). Fiji: an open-source platform for biological-image analysis. Nature Methods 9, 676–682. 10.1038/nmeth.2019.

